# Comparison of DNA methylation patterns across tissues from long and short read technologies in an emerging model species

**DOI:** 10.64898/2026.12.02.770876

**Authors:** Joshua Hufton, Arild Husby, Mats Olsson, Mette Lillie

**Affiliations:** Animal Ecology, Department of Ecology and Genetics, Uppsala University, Uppsala, Sweden; Evolutionary Biology, Department of Ecology and Genetics, Uppsala University, Uppsala, Sweden; Department of Biological and Environmental Sciences, University of Gothenburg, Gothenburg, Sweden

## Abstract

DNA methylation is a critical epigenetic mechanism involved in gene regulation and the maintenance of genome stability in vertebrates. It has been widely studied for its potential contributions to phenotypic diversity and adaptive processes. Selecting the optimal sequencing strategy for profiling DNA methylation, however, remains challenging, particularly in emerging model species. In this study, we compare Illumina short-read bisulfite sequencing (whole genome and reduced representation approaches) with PacBio long-read sequencing for generating high-resolution DNA methylation profiles across multiple individuals and two tissue types in an emerging model species, the sand lizard (*Lacerta agilis*). We evaluated how genomic features, such as CpG islands and repetitive elements, influence sequencing coverage and accuracy of methylation data. Our results demonstrate that methylation data completeness is strongly influenced by genomic CpG density, with technology-specific biases in the recovery and coverage of CpG-rich regions contributing substantially to differences among datasets. We also find that the choice of sequencing technology indirectly impacts the extent to which methylation patterns can be associated with gene expression profiles. These findings underscore the importance of considering underlying genomic architecture in epigenetic studies and highlight that both short- and long-read technologies produce incomplete methylome coverage. While short-read bisulfite sequencing remains cost-effective for large sample sizes, our findings highlight that careful evaluation of genomic characteristics and technology-specific limitations is essential for accurate interpretations of genome-wide patterns.

## Introduction

DNA methylation is a key epigenetic modification involved in the regulation of gene expression, transposable element silencing, genomic imprinting, and the maintenance of genome stability in vertebrates (Almeida et al., 2022; Gibney & Nolan, 2010; Moore et al., 2013; Zhou & Robertson, 2016). Variation in DNA methylation has been linked to both genetic factors and environmental influences, making it an important mechanism underlying phenotypic diversity and adaptation (Chapelle & Silvestre, 2022; Merenciano et al., 2024; Vernaz et al., 2021). Consequently, accurate characterization of methylation patterns within and between individuals is central to understanding vertebrate biology and evolution. DNA methylation has been extensively studied using bisulfite sequencing (BS-seq), which has long served as the standard method for mapping methylation at single-base resolution (Husby, 2020; Krueger, 2013; Olova et al., 2018; Raine et al., 2017). BS-seq relies on bisulfite conversion to detect methylation, whereby unmethylated cytosines are converted to uracil and methylated cytosines remain as cytosines. During mapping, we are thereby able to distinguish between methylated and unmethylated sites (Frommer et al., 1992). BS-seq has generated important insights into the genetic basis of methylation variation (Adrian-Kalchhauser et al., 2020; Klughammer et al., 2023; Villicaña & Bell, 2021) and the responsiveness of methylation patterns to environmental conditions (Bogan & Yi, 2024). There are several biases and challenges associated with bisulfite sequencing, however, including a tendency to over-estimate global methylation levels (Beck et al., 2022; de Abreu et al., 2025; Gouil & Keniry, 2019; Olova et al., 2018) and problems with DNA degradation from the harsh bisulfite conversion (Clark et al., 2006; Olova et al., 2018; Tanaka & Okamoto, 2007). Recent advancements in long-read sequencing technologies, including PacBio (Flusberg et al., 2010) and Oxford Nanopore Technologies (Simpson et al., 2017), have enabled the detection of methylated bases through their effect on sequencing kinetics, such as pulse width and interpulse duration (Flusberg et al., 2010).

Most studies assessing patterns of DNA methylation in natural populations have to date relied on BS-seq methods but increasing availability of long read technology, and particularly the development of highly accurate HiFi sequencing, has greatly expanded the potential for genome-wide methylation analyses (Amarasinghe et al., 2020; Husby, 2022). This enables increasingly comprehensive characterization of methylomes in natural populations but it is often not obvious whether long-read methods or BS-seq methods are best suited given the trade-offs between costs, number of individuals to sequence, sequencing coverage and biases introduced by each method. For example, a challenge in many wild populations is that the reference genome may often contain gaps, mis-assemblies and mis-annotations. In such scenarios, long-read methods could give important advantages compared to BS-seq methods despite their higher cost (Fraga & Esteller, 2002; Olova et al., 2018). Comparing and evaluating available approaches can therefore be valuable to inform study design and method selection, and potentially provide insights into how long-read and BS-seq can be integrated to improve biological interpretation in non-model organisms.

Our aim was to compare DNA methylation profiles generated using PacBio HiFi sequencing with those obtained from short-read BS-seq approaches, including whole-genome bisulfite sequencing (WGBS) and reduced-representation bisulfite sequencing (RRBS), in the sand lizard (*Lacerta agilis*). We assess methylation patterns across two tissue types, blood and tail tissue, and evaluate the extent to which different technologies capture genomic features and produce concordant methylation estimates. In particular, we investigate how genomic features such as CpG density and repetitive DNA influence methylation detection and coverage across sequencing platforms. By combining whole-methylome PacBio data with BS-seq data, we examine how methodological differences may impact our understanding of the primary functions of DNA methylation, including gene regulation and transposable element silencing. Using long-read methylation profiles as a reference, we evaluate the strengths, limitations and biases of the two most commonly used short-read approaches and identify factors that influence the recovery and interpretation of methylation patterns in an emerging model species.

## Methods

To obtain DNA methylation information, PacBio HiFi data was generated from an adult tail tissue sample. We also generated BS-seq data from adult blood samples using both RRBS and WGBS, and for hatchling tail tissue samples for both RRBS and WGBS. An overview of samples and the sequencing technologies used is summarised in Figure 1.

**Figure 1.**
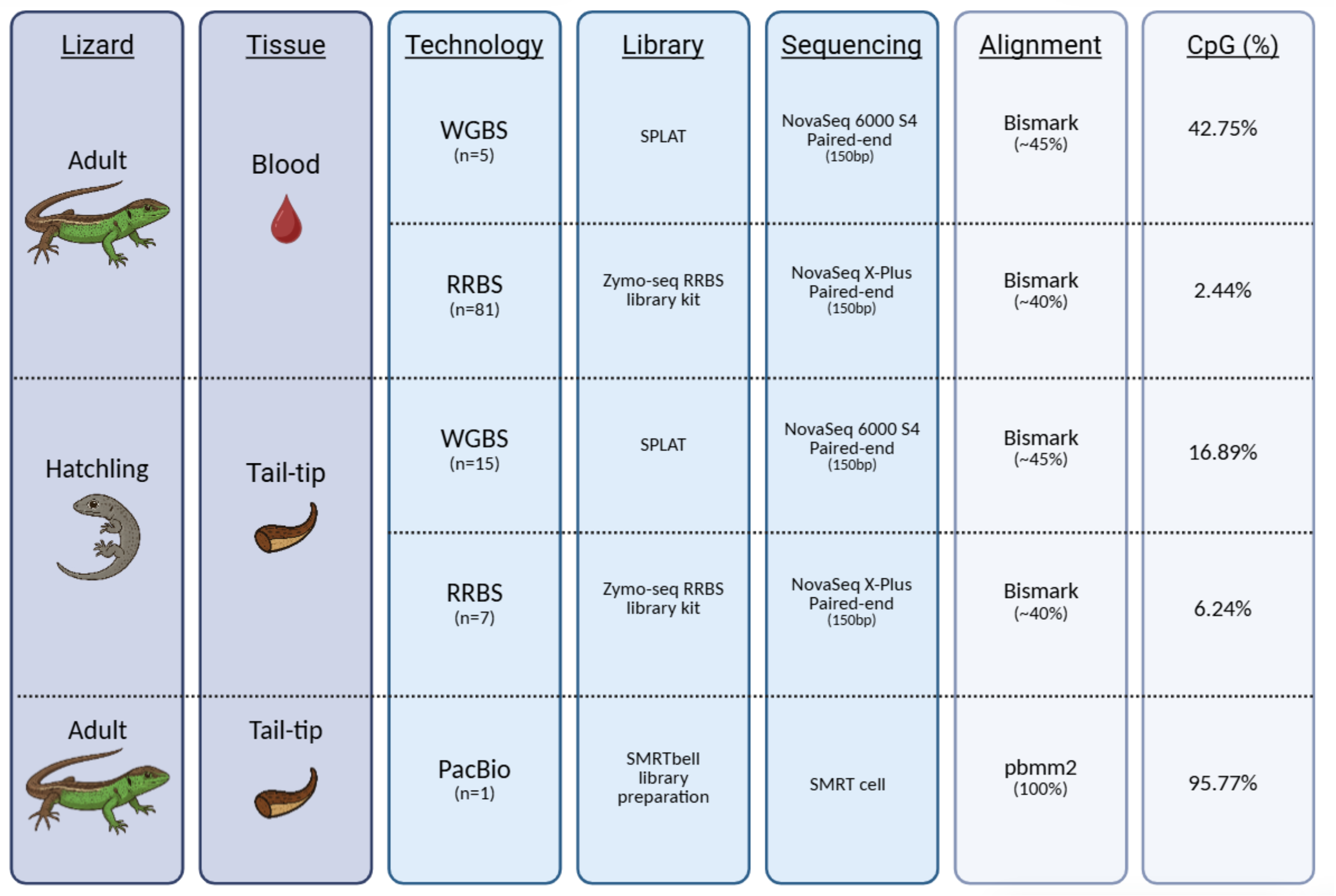
Overview of samples, sequencing approaches, bioinformatic processes and CpG extraction involved in our study.

### PacBio HiFi data

PacBio HiFi long-read sequencing data was generated for sand lizard tail tissue. This tissue sample was opportunistically collected after caudal autotomy that occurred during handling. The shed tail was stored immediately at -80°C. DNA extraction, library preparation and sequencing were carried out by the Uppsala Genome Centre (UGC), NGI-SciLifeLab, Uppsala. High molecular weight DNA was extracted from muscle from a section of the tail using the Nanobind High Molecular Weight DNA extraction kit for animal tissue (cat no. 103-260-000, PacBio). Library preparation was performed using SMRTbell library preparation and sequenced on one PacBio Revio SMRT cell 25M. PacBio reads were aligned to the *L. agilis* reference genome (GenBank assembly: GCA_009819535.1) using ‘pbmm2 v. 1.13.0’ (https://github.com/PacificBiosciences/pbmm2) (alignment rate = 100%). Methylation scores were called using ‘pb-CpG-tools v. 3.0.0’ via conda.

### Whole-genome bisulfite sequencing (WGBS)

Tail tissue samples were taken from hatchlings by cutting the tip of the tail with scissors and then immediately placed in 95% ethanol and stored at -30°C, as previously described (Hansson et al 2024). Whole-blood samples were taken by puncturing the *vena angularis* in the corner of the mouth with a 50 µl capillary tube and placed in 95% ethanol. DNA was extracted from samples by TATAA Biocenter, Gothenburg, using the Mag-Bind Blood & Tissue DNA HDQ Kit (cat no. M6399-01, Omega Bio-tek) and a KingFisher Flex automated extraction system (Thermo Fisher Scientific). WGBS libraries were prepared by SNP&SEQ using SPlinted Ligation Adapter Tagging (SPLAT) (Raine et al., 2017) and sequenced paired-end 150 cycles in one Illumina NovaSeq 6000 S8 lane.

WGBS reads were trimmed using ‘TrimGalore v. 0.6.1’ with “paired” options (Krueger, 2013). Trimmed reads were then aligned to the *L. agilis* reference genome (GenBank assembly: GCA_009819535.1) using ‘bismark v. 0.23.1’ (Krueger & Andrews, 2011). WGBS data was deduplicated using ‘deduplicate_bismark’ and methylation data was then extracted using ‘bismark_methylation_extractor’ function. We used the additional parameters ‘--ignore 10 --ignore_r2 10’ and ‘--ignore_3prime_r2 1’ due to visible methylation biases at the start and end of each read in M-bias plots (M-bias plots after trimming; Supplementary Figure S1). This bias is a well-documented occurrence in RRBS and WGBS Hansen et al., (2012).

### Reduced-representation bisulfite sequencing (RRBS)

Blood samples (collection method above) were stored in DNA/RNA shield (cat no. R1100, Zymo-Research) at -30°C. DNA and RNA was extracted from blood samples using the Quick-DNA/RNA miniprep plus kit (cat no. D7005, Zymo-Research). The standard protocol was optimized for reptilian blood, including a proteinase-K digestion 55°C for 15 mins, followed by the addition of isopropanol in a 1:1 ratio to precipitate DNA. An additional DNase treatment was used during RNA purification. DNA was cleaned afterwards using a Genomic DNA Clean & Concentrator kit (cat no. D4011, Zymo-Research). RRBS libraries were prepared following Zymo-Seq RRBS Library Kit protocol (cat no. D5461, Zymo-Research), using 100ng of input DNA. Libraries sequenced with paired-end 150 cycles across two 25B lanes on NovaSeq X Plus system by the SNP&SEQ Platform, Uppsala.

RRBS reads were trimmed using ‘TrimGalore v.0.6.1’ with the ‘--rrbs’ ‘--non_directional’ and ‘--paired’ options (Krueger, 2013; Martin, 2011). In addition to trimming adapters, these options also trim 2 bp from the 3’ end of read 1 and 2 bp from their 5’ end of read 2. This option also trims the first 2 bp of sequences starting with “CAA” or “CGA”, to remove potential methylation-biased bases from the end-repair reaction. Due to visible methylation biases in M-bias plots (M-bias plots after trimming; Supplementary Figure S1), we also used an additional trimming step with ‘cutadapt v. 5.0’ (Martin, 2011) to remove 5 bases from the 5′ end and 3 bases from the 3′ end of both read 1 and 2. RRBS reads were aligned to the *L. agilis* reference genome (GenBank assembly: GCA_009819535.1 containing 21,367,832 CpG sites) using ‘bismark v. 0.23.1’ (Krueger & Andrews, 2011) in ‘--non_directional’ mode. Methylation data was then extracted using the ‘bismark_methylation_extractor’ function.

### RNA-seq

RNA extracted from blood samples (details above) had RIN scores ranging from 4.8 to 8.6 (median: 7.3; IQR: 6.4–7.7) and was sent for library preparation and sequencing to Novogene (United Kingdom) (n = 78). RNA sequencing libraries were generated using a Plant and Animal Eukaryotic mRNA library preparation (poly A enrichment) protocol and sequenced with 150 bp paired end reads on a NovaSeq X Plus system. Post-sequencing quality metrics confirmed high data quality across all samples (Q20 >96%; Q30 >91%; base error rate 0.01%). Effective read rate was also high quality across most samples (median: 96.3 %; IQR: 93.9-97%) except one which showed a much lower effective read rate 49.73% (sample ID: M41) but was retained for downstream analysis. RNA-seq data was trimmed using ‘trimmomatic v. 0.39’ (Bolger et al., 2014) and aligned to the *L. agilis* reference genome using ‘star v. 2.7.11a’ (Dobin et al., 2013). Subread ‘featureCounts v. 2.0.3’ (Liao et al., 2014) was used to generate count matrix from sorted bam files. Inspection of the count matrix revealed extremely low feature counts in one sample (sample ID: F45) and was removed from subsequent analysis. Sample M41, which was identified as a potential problem in the post-sequencing QC, did not appear to be an outlier but to be cautious it was removed from further analysis. Inclusion or exclusion of outliers did not show any major impact of expression wide trends, as sample size was high (n = 78-76) and mean expression counts were used so outliers in individual level expression counts were negligible.

### Annotations

Genomic annotations were obtained from the *L. agilis* reference genome (GCF_009819535.1_rLacAgi1), which is an individual from the same population. Protein-coding genes were extracted from the genome annotation file (GFF), restricting the gene set (n = 14,092) to confidently annotated genes (i.e. excluding uncharacterized LOC genes and numerical gene identifiers, n = 8,607). The reason for excluding these was due to mis-annotations of TEs as genes, following the automated NCBI Eukaryotic Genome Annotation Pipeline. Genomic features were defined as transcription start sites (TSS; ±50 bp), promoters (−3 kb to −50 bp relative to the TSS), gene bodies, exons (n = 539,742), introns (n = 496,895), CpG islands (n = 122,289), transposable elements (TEs, n = 3,643,739), simple repeats/low-complexity repeats, and all remaining genomic regions (“Other”). CpG islands were identified using EMBOSS cpgplot with default criteria (minimum length 200 bp, GC content >50%, observed/expected CpG ratio >0.6). Repeat annotations were obtained from RepeatMasker and quality filtered using Smith–Waterman score above 225 (Smit et al., 2015; Smith & Waterman, 1981). Then grouped into transposable elements (DNA transposons (n = 545,218), LINEs (n = 1,564,206), LTRs (n = 163,288), SINEs (n = 359,473), and unknown elements (n = 1,011,554) and non-TE repeats (simple repeats and low-complexity regions).

### Analysis and visualisation

WGBS and RRBS bismark.cov.gz files were imported into R using ‘methylkit v. 1.32.1’ (Akalin et al., 2012), using the ‘unite’ function to find overlapping CpGs in every sample with coverage of at least 5x or above. Percentage methylation was calculated per individual per site and then and average percentages were calculated per site across all individuals and used for visualisation.

Heatmaps were generated using ‘genomation v. 1.38.0’ R-package (Akalin et al., 2015) . For each sequencing dataset, CpG sites overlapping each genomic feature were identified using the subsetByOverlaps() function from the GenomicRanges v. 1.59.0’ R-package (Lawrence et al., 2013). Pairwise comparisons were performed between datasets (PacBio versus WGBS, PacBio versus RRBS, WGBS versus RRBS, and tissue-specific comparisons). Only CpG sites with identical genomic coordinates in both datasets were retained. Matched CpGs were identified using an inner join on chromosome, start, and end coordinates. Additionally feature-specific interaction effects between genomic features and the relationship between datasets, were estimated using separate linear models per feature and comparison, this is due to non-exclusivity of CpGs between genomic features. Inter-individual variation was quantified by taking the mean of the CpG methylation variance across individuals (per genomic feature and dataset), and by taking the mean of the CpG methylation, median absolute deviation across individuals (per genomic feature and dataset).

Gene expression counts were obtained from RNA-seq data (n=76). For each gene, global expression levels were calculated as the mean of log-transformed counts across samples, while expression variability was quantified as the coefficient of variation (CV; standard deviation/mean expression) across samples. Mean methylation levels across samples were calculated within 50 bp genomic windows across the ±5 kb region surrounding each transcription start site (TSS), genomic windows without methylation information were removed. Window-based methylation estimates were correlated with either mean gene expression or expression variability using Spearman rank correlations. Correlations were calculated separately for CpG island-associated genes, non-CpG island-associated genes, and all genes combined. Correlation profiles were visualized using LOESS smoothing with 95% confidence intervals.

## Results and Discussion

### Genomic coverage across sequencing technologies

The PacBio dataset comprised 6.7 million reads, achieved a 100% alignment rate with median coverage of 67x (IQR 55–78) across the whole genome. This captured over 95% of genomic CpG sites after applying a 5× coverage filter (Figure 1, Figure 2a, Supplementary Figure S2), following recommendations for DMR analysis (Ziller et al., 2015). The alignment rates for WGBS and RRBS ranged between 40-45% across tissue types (Figure 1), which is comparable to bismark alignment rates reported in *Anolis sagrei,* ∼55% (Shealy et al., 2025). WGBS captured between 17-42 % of CpGs (Figure 1, Figure 2a, whole genome median coverage of 10.4x (IQR 8.8–12.6), Supplementary Figure S2) and RRBS captured on average 2-6 % of CpGs (whole genome median coverage of 36x (IQR 24-55), Figure 1, Supplementary Figure S2).

**Figure 2.**
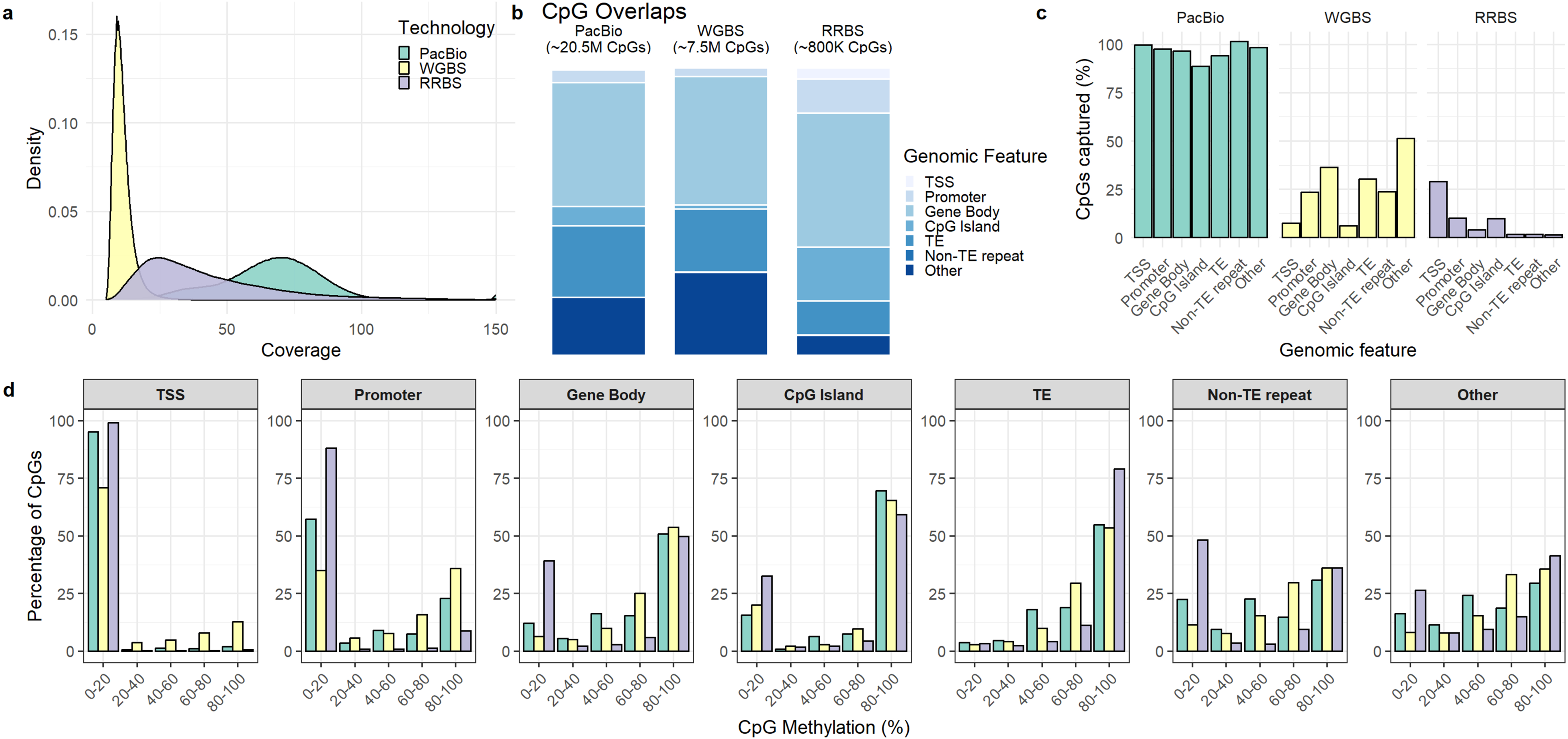
Summary of sequencing coverage, CpG capture and DNA methylation patterns across genomic features from PacBio Hifi reads, whole genome bisulfite sequencing (WGBS) and reduced representation bisulfite sequencing (RRBS). a) Smoothed histogram shows the coverage distribution between technologies after 5x coverage filtering and the x-axis limited at 150x. b) Bar chart shows % of CpGs within genomic features captured by the different technologies. c) Barplots showing the CpGs captured (%) compared to the reference genome, per technology and genomic feature. d) Binned histograms show % of CpGs with a given methylation % per genomic feature and between different technologies.

In general, we found concordant patterns of genome-wide pattern of DNA methylation using all three methods, such that TSSs that were CpG-rich had low DNA methylation, compared to those without CpGs, and that CpGis without a TSS were highly methylated and often associated with TEs (Figure 3, Supplementary Figure S3 and S4). This methylation pattern is the typical for vertebrates (Klughammer et al., 2023; Long et al., 2013). As expected, RRBS captured the lowest amount of CpGs present in the genome (Figure 2) and WGBS captured a higher proportion of CpG sites compared to RRBS. The capture of CpG sites declined with increasing sample size, however, likely reflecting high inter-individual variation in CpG coverage (Figure 1, Supplementary Figure S5). This was also observed within tissues, where down-sampling to the minimum sample size (n=5) for each technology increased the number of CpG sites retained, by up to 215%, compared to the full datasets. This is likely due to large variation in sequencing coverage among individuals and was particularly notable in the WGBS data, which often results in lower alignment rates and reduced data yield in non-model species (Lea et al., 2017). These technological biases associated with WGBS advocate for their analysis with DMR-focused methods that borrow information across neighboring CpGs, rather than analyses restricted to individual CpG sites (Korthauer et al., 2019; Shafi et al., 2018; Zhang et al., 2018). These also highlight the importance of technological considerations and sample size when it comes to estimating genome wide methylation patterns (Klughammer et al., 2023; Ziller et al., 2015). We next compared how the different technologies captured DNA methylation patterns across genomic features and patterns of CpG compositions (Figure 2c). PacBio provided the most complete information across all regions and genomic features (Figure 2b and 2c). In contrast, WGBS data coverage was depleted in TSS and CpGi but captured a greater breadth of the genome (Figure 2b and 2c). The WGBS data also confirmed a known technical challenge wherein repeat-rich regions and higher GC and/or CpG content often resulted in lower coverage (Laine et al., 2022; Olova et al., 2018; Treangen & Salzberg, 2012). This was demonstrated by CpGis having high missingness in the WGBS data (Figure 2b and 2c), with slightly reduced coverage (Supplementary Figure S6), and higher missingness of CpGis overlapping TEs (Supplementary Figure S4). The RRBS data was as expected highly enriched for CG-rich regions of the genome, including CpGis and gene regions (TSS, promoters and gene bodies, see Figure 2b and 2c). This enrichment is expected due to the action of the digestion enzyme targeting CpG-repeats (Krueger, 2013; Paun et al., 2019). Repeat regions were better captured by PacBio long reads and WGBS (Figure 2b and 2c), most likely due to reduced GC content and hypermethylation CpG bias in these regions, which RRBS struggles to detect.

**Figure 3.**
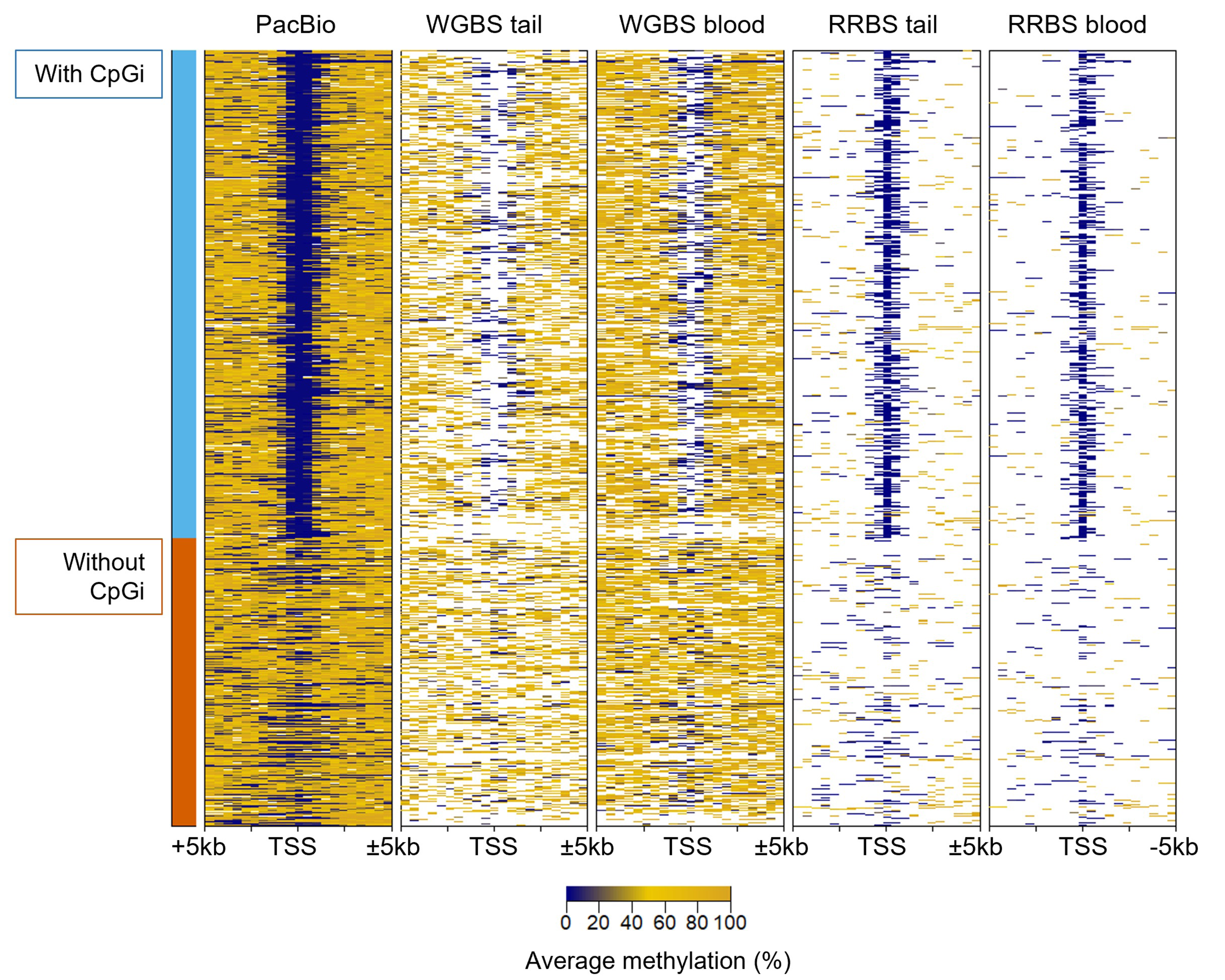
Heatmaps showing average methylation (%) centred around TSS with 5kb up and downstream, each row represents one gene and columns correspond to different technologies and/or tissues. Genes are separated into with or without CpGi (left).

By comparing DNA methylation patterns across different genomic features from the different technologies, we found that methylation levels within the same feature vary among technologies. For example, while CpGs are generally unmethylated in TSSs, WGBS detected a higher fraction of highly methylated CpGs compared to the PacBio and RRBS datasets (Figure 2d). Promoters also showed variation in methylation and intermediate to high methylation of promoters was better captured by PacBio and WGBS and was underrepresented in the RRBS data (Figure 2d). Gene bodies tended to be either completely methylated or show high methylation levels (60-80%) in PacBio and WGBS, whereas in RRBS there was a bias towards unmethylated CpGs (Figure 2d). In contrast, CpGi methylation patterns were similar across all technologies as was methylation of TEs which tended to be hypermethylated across all technologies (Figure 2d). Non-TE repeats exhibited greater variation in methylation levels than most other genomic features, with a slight trend toward hypermethylation in both PacBio and WGBS but the RRBS data showed instead an enriched for hypomethylated CpGs. Other CpGs (referring to any CpG not overlapping with any genomic region) showed and even distribution across methylation levels across the different technologies (Figure 2d).

### Comparison of DNA methylation patterns across technologies and tissues

We found overall high concordance when comparing methylation levels at individual CpG sites covered by all technologies (PacBio, WGBS and RRBS), with the strongest correlations observed in the comparisons involving RRBS (R=0.96–0.99; Figure 4, same patterns for levels of agreement, weighted cohens kappa: Supplementary Figure S7). This is likely a result of conserved DNA methylation patterns in CpG-dense regions (Figure 3). We found a weaker correlation in DNA methylation comparing PacBio vs WGBS data from tail tissues across all CpGs (R=0.68) as was the comparison between the WGBS datasets (tail tissue vs blood; R=0.74). These results are similar to those reported in Terzian et al., (2025) who reported a correlation coefficient of 0.8 between WGBS and PacBio across all CpGs in *Coturnix japonica* (quail) but is somewhat lower than that reported from human studies (Foox et al., 2021; Promsawan et al., 2025; Sigurpalsdottir et al., 2024; Silva et al., 2022), which may reflect differences in reference genome quality.

**Figure 4.**
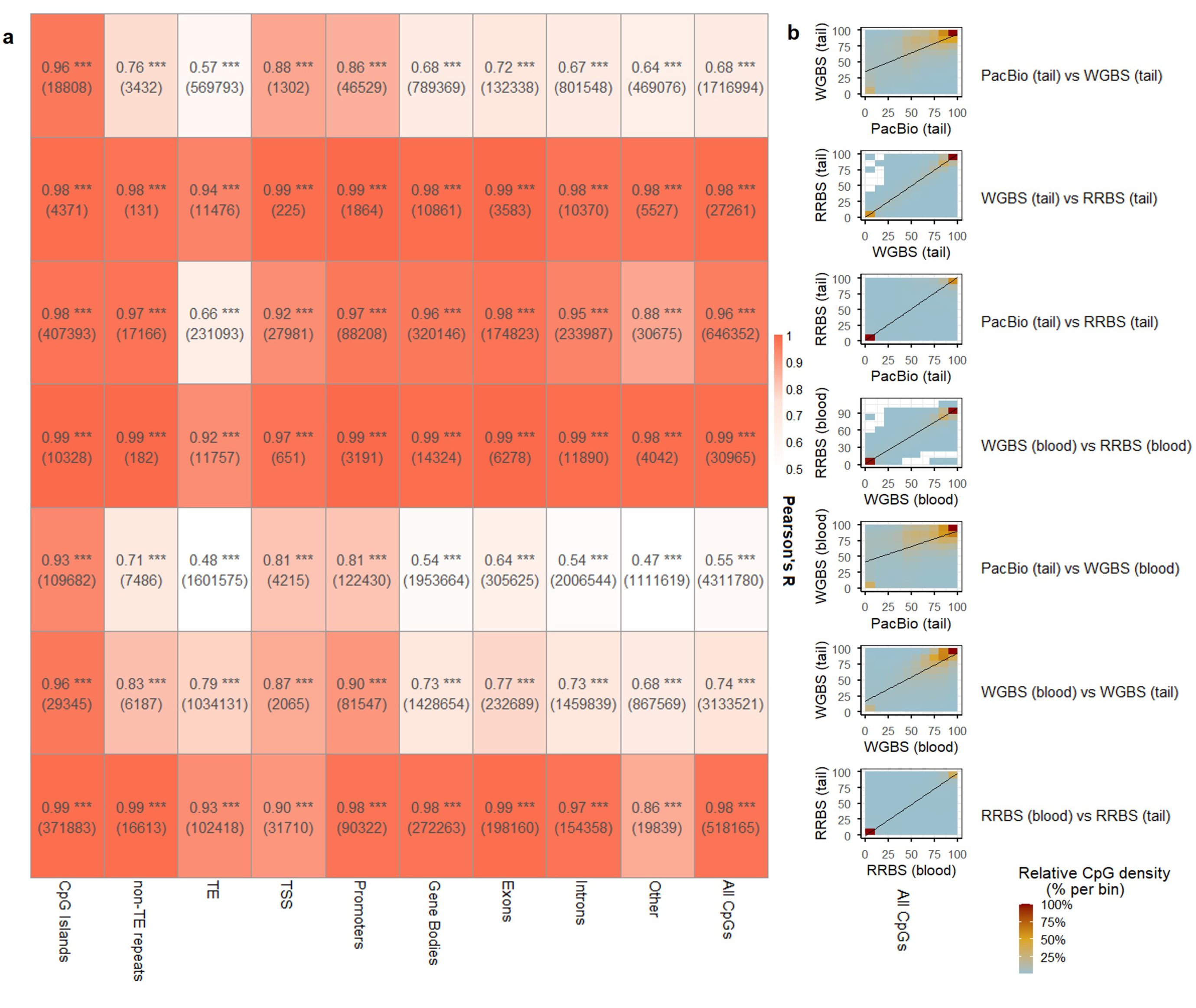
a) Heatmap showing Pearson’s correlation coefficients of DNA methylation for shared CpGs between technologies (row 1-5) and between tissues (row 5-6), for each genomic context and for all CpGs. Symbols (*, **, ***, N.S.) represent p-value from Pearsons’s correlation test. b) CpG density plots for All CpGs within a given comparison, colours correspond to the relative CpG density within each cell, missing cells contain zero CpGs, and the black line indicates Pearson’s R correlation coefficient between datasets.

Interestingly, while the concordance between DNA methylation levels across technologies was high it was substantially modulated by the genomic context (Supplementary Figure S8 and Table S2). The correlations in DNA methylation across technologies varied more across genomic features than across tissues (Figure 4). For example, the correlations between ‘PacBio (tail) vs WGBS (tail)’ and ‘WGBS (blood) vs WGBS (tail)’ differed between genomic features, with high correlations in CpGis (R=0.96), and TSS (R=0.89-0.91), but weak correlations in TEs (R=0.57-0.79) (Figure 4). These results imply that CpG-dense regions tend to have more conserved methylation status, which is in line with other studies (Jiang et al., 2014; Long et al., 2016). The highest correlations across features were between BS-seq technologies within tissues (i.e. ‘WGBS (blood) vs RRBS (blood)’ and ‘WGBS (tail) vs RRBS (tail)’) as well as the between the two RRBS datasets (i.e. ‘RRBS (tail)’ and ‘RRBS (blood)’) (Figure 4, Supplementary Figure S9). This pattern is driven by respective missingness and CpG quantity in BS-seq technologies corresponding to fewer overlapping CpGs and in general higher correlation coefficients. Comparison between tissues within respective BS-seq technologies also reflected a similar pattern, with RRBS correlation coefficients being higher than WGBS (Liu et al., 2024; Nuttall et al., 2025; Olova et al., 2018).

We observed differences in inter-individual variation between genomic features when comparing RRBS and WGBS technologies (Supplementary Figure S5). The average median absolute deviation (MAD) and variance (Supplementary Figure S5) across individuals were heavily context dependent, where RRBS data showed less variability across all CpG sites compared to WGBS. Inter-individual variability differed among genomic features, however, and CpGi and TSSs showed the least variability, followed by moderate variability in promoters and exons. We found highest variability in TEs, gene bodies, and introns (Supplementary Figure S5). This pattern was most apparent in the WGBS owing to the broader coverage of genomic features, but still partially visible in the RRBS data (Figure 2b and c). One exception was non-TE repeats, which appeared to have substantially higher variability in WGBS than RRBS, mainly due to the capture of CpGs outside of CpG-dense regions in WGBS (TEs and gene bodies). The presence of these features also lowered the overall correlations in these technologies (Figure 4a). Thus, our results demonstrate that different technologies may result in distinct DNA methylation profiles in this non-model vertebrate genome for a given genomic feature. This is a particularly important consideration for broad comparative methylation studies across species/taxa, for which CpG content and subsequent sequencing bias can cause inferential problems (Angeloni & Bogdanovic, 2021; Klughammer et al., 2023).

### Biased inference of genome-wide methylation and associations with gene expression

Comparing patterns in methylation across genes and technologies, there were strong similarities across sample types and generally stronger concordance in functional regions e.g. CpGi, TSS and promoters (Figure 3 and Figure 4) and in hypomethylated CpGs (Figure 4b and Supplementary Figure S9). In contrast, intermediately methylated sites (50–90%) showed lower concordance between technologies. Sites with intermediate methylation appeared to be captured better by PacBio and WGBS (Figures 2d and 4b), as were genomic features enriched for intermediate CpGs (Figure 2b and Supplementary Figure S9). Interactions between other genomic features (TEs and non-TE repeats) also impacted methylation levels but these effects appear dependent on CpGi presence (Supplementary Figure S3 and S9). While the different technologies had overall strong similarities in the methylation signatures they detect, the choice of technology also led to considerable differences in the CpGs captured (Figures 2c, 4 and Supplementary Figure S4). This variation in sampling of CpG sites have large implications for inferring genome-wide methylome patterns (Figures 2c, 4 and Supplementary Figure S4).

Associations between methylation and gene expression are well documented (Anastasiadi et al., 2018; Lin et al., 2021; Lundregan et al., 2026; Ruhr et al., 2021), and here we demonstrate how these signals can be impacted by technological biases (Figure 5). PacBio data provides the most complete methylome and therefore also the most accurate relationship between methylation and expression. Methylation levels and gene expression levels show a weak negative correlation in the TSS (near zero) and partially upstream, and a positive correlation in the gene body start (∼1000 bp+) (Figure 5a). This relationship is partially modulated, however, by a gene’s TSS association to CpGis, as TSSs without CpGis tend to have stronger negative correlations in the TSS and weaker positive correlations in the gene body start (Figure 5a). Methylation level and gene expression variability show weak positive correlations in the TSS (near zero) and partially upstream, and a negative correlation in the gene body start (∼1000 bp+) (Figure 5b). Again, this relationship was partially modulated by a genes TSS association to CpGis, TSSs without CpGis tend to have stronger positive correlations in the TSS and weaker negative correlations in the gene body start (Figure 5b). Technological biases in WGBS and RRBS shift these relationships towards their respective enrichment/depletion for genes with or without CpGi (Figure 3 and 5), reflecting how platform-specific limitations can distort genome-wide patterns and consequently bias biological inference.

**Figure 5.**
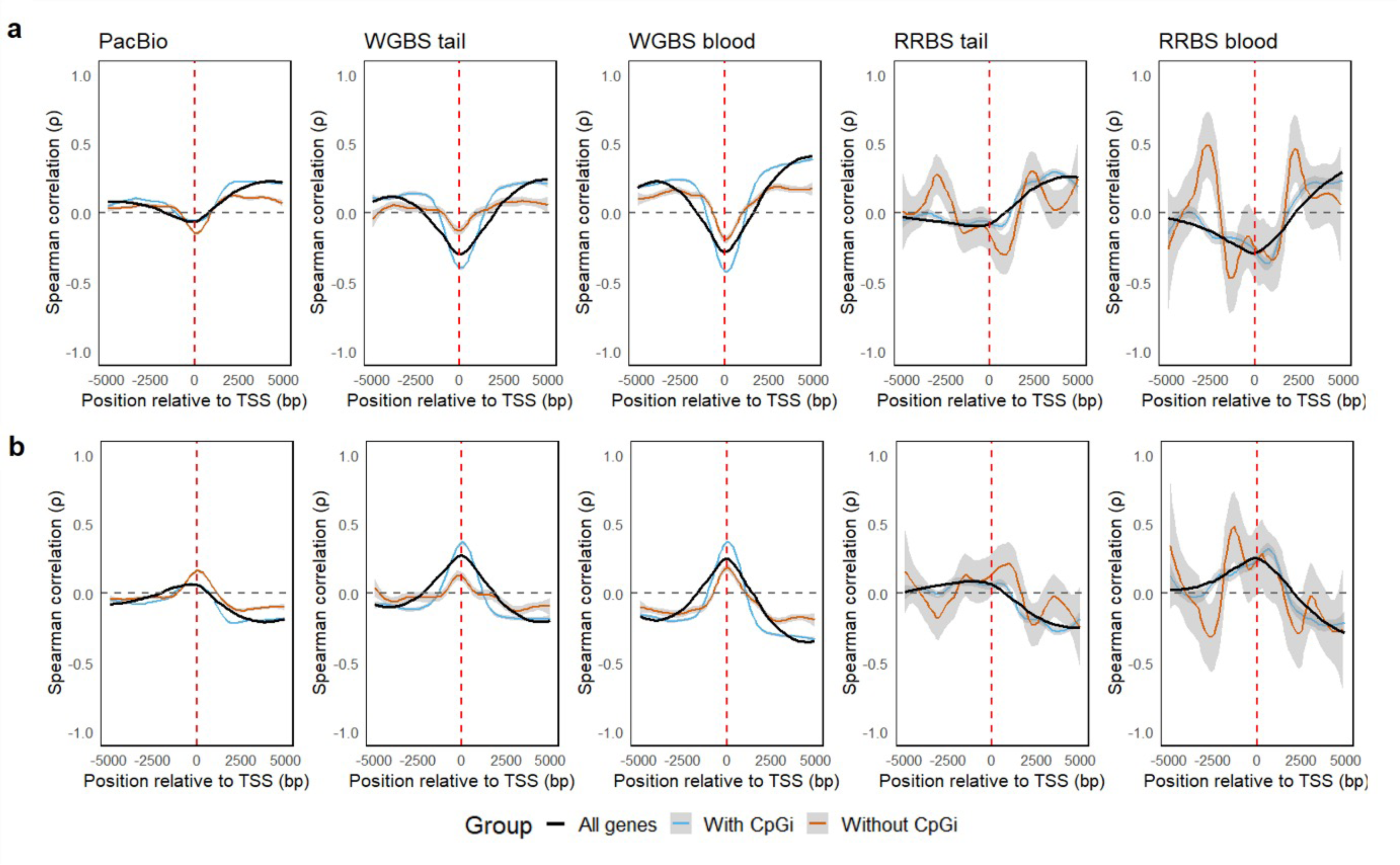
Spearman correlations between mean methylation profiles and gene expression features, across ±5 kb regions surrounding transcription start sites (TSSs, 50bp windows), across technologies and tissues. a) Show correlations between methylation and mean gene expression. b) Show correlations between methylation and expression variability (coefficient of variation, CV). Black line shows all genes, blue line shows genes with TSSs overlapping CpGis and orange line shows genes with TSSs not overlapping CpGis. Lines represent LOESS-smoothed Spearman correlations with 95% confidence intervals. The red dashed line marks the TSS, and the grey dashed line indicates zero correlation.

While traditional short-read methods offer single-base resolution, they inherently struggle with mapping bias in CG-rich regions and repetitive elements and suffer from biased coverage due to harsh bisulfite treatment during library preparation. In contrast, PacBio HiFi sequencing directly detects 5-methylcytosine (5mC) from native DNA using polymerase kinetics thereby eliminating chemical conversion artifact and allowing long highly accurate reads to span complex genomic features(Amarasinghe et al., 2020; Lanciano & Cristofari, 2020). PacBio HiFi sequencing is still expensive compared to BS-seq technologies however which are more cost effective methods of extracting methylation data from multiple samples. Our work highlights that the choice of technology will bias the representation of genomic features available in their data and that this has important implications for downstream analyses. For example, as RRBS enriches for CpG-dense regions, which are often enriched in TSSs and promoters, this approach would be most valuable for studies of methylation patterns and differential methylation studies focused on CpG rich TSSs and promotors (Deaton & Bird, 2011). On the other hand, WGBS provides genome-wide methylation information, including TEs, but we experienced that achieving high, uniform per-site coverage across multiple individuals is limited by sequencing depth and uneven coverage, perhaps in part due to the high repeat content (33.4-56.33%) of squamate genomes (Pasquesi et al., 2018)). The PacBio methylation data offer the highest completeness across genomic features thereby allowing high resolution detection of methylation across the genome (Flusberg et al., 2010; Foox et al., 2021). For investigating the role or TEs and structural variation and genomic rearrangements and its interactions with the methylation landscapes, long-read methylation is therefore highly valuable (Edwards et al., 2025; Gray, 2000; Stuart et al., 2026). While BS-seq struggles to achieve adequate resolution in specific regions, utilizing high resolution long-read data can help make inferences from noisier BS-seq data, with the added benefits of higher sample sizes (Stuart et al., 2026). Given that most contemporary reference genome projects now rely on long-read sequencing technologies, the availability of long-read methylation information will increase rapidly across non-model taxa and creates new opportunities to combine comprehensive methylome characterization from long-read data with the statistical power afforded by larger BS-seq datasets. This opens the possibility for detailed characterisation of DNA methylation across taxa, tissues and genomic features in future ecological and evolutionary epigenetic studies.

## Conclusion

In this study, we demonstrate how different genomic features can modify patterns of DNA methylation depending on which sequencing technologies are used to capture DNA methylation patterns in a non-model species. We show that all technologies recover the major functional features of vertebrate methylomes: hypomethylation in and around TSSs, in conjunction with CpG islands (Moore et al., 2013; Suzuki & Bird, 2008) as well as the widespread hypermethylation of TEs. However, we also detect substantial differences in CpG representation and genomic coverage resulting from technology-specific biases, which have the potential to shape inferences of associations between DNA methylation and gene expression. We also demonstrate that analysing BS-seq methylation patterns alongside high resolution long-read data can be highly informative because the extensive genomic coverage provided by long read sequencing can serve as a valuable backbone reference and help identify regions that are underrepresented in BS-seq datasets. Collectively, our findings highlight that methodological choice can influence both the methylation patterns detected and the biological conclusions drawn from them. We therefore advocate interpreting bisulfite sequencing-derived methylation profiles with appropriate consideration of technology-specific biases in CpG representation and coverage. Future studies should aim to integrate long-read and BS-seq approaches to improve methylome characterization and strengthen biological inference in non-model organisms.

## Data availability statement

The sequencing data underlying this article are available in European Nucleotide Archive (ENA) at https://www.ebi.ac.uk/ena/ under accession numbers PRJEB113438 and PRJEB123366. Code and metadata underlying analyses in this project are available via https://github.com/Lillie-lab/Comparison-of-DNA-methylation-patterns and Zenodo https://doi.org/10.5281/zenodo.24684648.

## Acknowledgements

The authors acknowledge support from the National Genomics Infrastructure (NGI) / Uppsala Genome Center and UPPMAX for High Molecular Weight DNA extraction, massive parallel sequencing and computational infrastructure that produced the PacBio long read sequencing dataset. Work performed at NGI / Uppsala Genome Center has been funded by RFI / VR and Science for Life Laboratory, Sweden. Short-read sequencing was performed by the SNP&SEQ Technology Platform in Uppsala. The facility is part of the National Genomics Infrastructure (NGI) Sweden and Science for Life Laboratory. The SNP&SEQ Platform is also supported by the Swedish Research Council and the Knut and Alice Wallenberg Foundation. Authors also acknowledge Novogene UK for RNA sequencing services.

Data handling and computations were enabled by resources provided by the National Academic Infrastructure for Supercomputing in Sweden (NAISS) at UPPMAX, funded by the Swedish Research Council through grant agreement no. 2022-06725 (including project numbers: NAISS 2024/5-209, NAISS 2024/6-81, UPPMAX 2025/2-56, UPPMAX 2025/2-508). Authors disclose their use of AI tools for coding assistance, with full guidance, oversight and verification by the authors.

## Ethical approval

This research was conducted at the University of Gothenburg under a scientific research permit (ldnr. 002826, Dnr. 5.8.18-06493/2020) issued by the Animal Ethics Committee at the University of Gothenburg, Sweden.

## References

Adrian-Kalchhauser, I., Sultan, S. E., Shama, L. N. S., Spence-Jones, H., Tiso, S., Keller Valsecchi, C. I., & Weissing, F. J. (2020). Understanding “Non-genetic” Inheritance: Insights from Molecular-Evolutionary Crosstalk. In Trends in Ecology and Evolution (Vol. 35, Number 12). 10.1016/j.tree.2020.08.011

Akalin, A., Franke, V., Vlahoviček, K., Mason, C. E., & Schübeler, D. (2015). Genomation: A toolkit to summarize, annotate and visualize genomic intervals. Bioinformatics, 31(7). 10.1093/bioinformatics/btu775

Akalin, A., Kormaksson, M., Li, S., Garrett-Bakelman, F. E., Figueroa, M. E., Melnick, A., & Mason, C. E. (2012). MethylKit: a comprehensive R package for the analysis of genome-wide DNA methylation profiles. Genome Biology, 13(10). 10.1186/gb-2012-13-10-R87

Almeida, M. V., Vernaz, G., Putman, A. L. K., & Miska, E. A. (2022). Taming transposable elements in vertebrates: from epigenetic silencing to domestication. Trends in Genetics, 38(6), 529–553. 10.1016/j.tig.2022.02.009

Amarasinghe, S. L., Su, S., Dong, X., Zappia, L., Ritchie, M. E., & Gouil, Q. (2020). Opportunities and challenges in long-read sequencing data analysis. Genome Biology, 21(1), 30. 10.1186/s13059-020-1935-5

Beck, D., Ben Maamar, M., & Skinner, M. K. (2022). Genome-wide CpG density and DNA methylation analysis method (MeDIP, RRBS, and WGBS) comparisons. Epigenetics, 17(5). 10.1080/15592294.2021.1924970

Bogan, S. N., & Yi, S. V. (2024). Potential Role of DNA Methylation as a Driver of Plastic Responses to the Environment Across Cells, Organisms, and Populations. In Genome Biology and Evolution (Vol. 16, Number 2). Oxford University Press. 10.1093/gbe/evae022

Bolger, A. M., Lohse, M., & Usadel, B. (2014). Trimmomatic: A flexible trimmer for Illumina sequence data. Bioinformatics, 30(15), 2114–2120. 10.1093/bioinformatics/btu170

Chapelle, V., & Silvestre, F. (2022). Population Epigenetics: The Extent of DNA Methylation Variation in Wild Animal Populations. Epigenomes, 6(4). 10.3390/epigenomes6040031

Clark, S. J., Statham, A., Stirzaker, C., Molloy, P. L., & Frommer, M. (2006). DNA methylation: Bisulphite modification and analysis. Nature Protocols, 1(5). 10.1038/nprot.2006.324

de Abreu, A. R., Ibrahim, J., Lemonidis, V., Mateiu, L., Van Camp, G., & Op de Beeck, K. (2025). Comparison of current methods for genome-wide DNA methylation profiling. Epigenetics and Chromatin, 18(1). 10.1186/s13072-025-00616-3

Deaton, A. M., & Bird, A. (2011). CpG islands and the regulation of transcription. Genes and Development, 25(10), 1010–1022. 10.1101/gad.2037511

Dobin, A., Davis, C. A., Schlesinger, F., Drenkow, J., Zaleski, C., Jha, S., Batut, P., Chaisson, M., & Gingeras, T. R. (2013). STAR: Ultrafast universal RNA-seq aligner. Bioinformatics, 29(1), 15–21. 10.1093/bioinformatics/bts635

Edwards, S. V., Fang, B., Khost, D., Kolyfetis, G. E., Cheek, R. G., DeRaad, D. A., Chen, N., Fitzpatrick, J. W., McCormack, J. E., Funk, W. C., Ghalambor, C. K., Garrison, E., Guarracino, A., Li, H., & Sackton, T. B. (2025). Multispecies pangenomes reveal a pervasive influence of population size on structural variation. Science, 390(6778). 10.1126/science.adw1931

Flusberg, B. A., Webster, D. R., Lee, J. H., Travers, K. J., Olivares, E. C., Clark, T. A., Korlach, J., & Turner, S. W. (2010). Direct detection of DNA methylation during single-molecule, real-time sequencing. Nature Methods, 7(6). 10.1038/nmeth.1459

Foox, J., Nordlund, J., Lalancette, C., Gong, T., Lacey, M., Lent, S., Langhorst, B. W., Ponnaluri, V. K. C., Williams, L., Padmanabhan, K. R., Cavalcante, R., Lundmark, A., Butler, D., Mozsary, C., Gurvitch, J., Greally, J. M., Suzuki, M., Menor, M., Nasu, M., … Mason, C. E. (2021). The SEQC2 epigenomics quality control (EpiQC) study. Genome Biology, 22(1). 10.1186/s13059-021-02529-2

Fraga, M. F., & Esteller, M. (2002). DNA methylation: A profile of methods and applications. In BioTechniques (Vol. 33, Number 3). 10.2144/02333rv01

Frommer, M., McDonald, L. E., Millar, D. S., Collis, C. M., Watt, F., Grigg, G. W., Molloy, P. L., & Paul, C. L. (1992). A genomic sequencing protocol that yields a positive display of 5-methylcytosine residues in individual DNA strands. Proceedings of the National Academy of Sciences of the United States of America, 89(5). 10.1073/pnas.89.5.1827

Gibney, E. R., & Nolan, C. M. (2010). Epigenetics and gene expression. Heredity, 105(1), 4–13. 10.1038/hdy.2010.54

Gouil, Q., & Keniry, A. (2019). Latest techniques to study DNA methylation. In Essays in Biochemistry (Vol. 63, Number 6). 10.1042/EBC20190027

Gray, Y. H. M. (2000). It takes two transposons to tango: Transposable-element-mediated chromosomal rearrangements. Trends in Genetics, 16(10). 10.1016/S0168-9525(00)02104-1

Hansen, K. D., Langmead, B., & Irizarry, R. A. (2012). BSmooth: from whole genome bisulfite sequencing reads to differentially methylated regions. Genome Biology, 13(10). 10.1186/gb-2012-13-10-R83

Hansson, A., Wapstra, E., While, G. M., & Olsson, M. (2024). Sex and early-life conditions shape telomere dynamics in an ectotherm. Journal of Experimental Biology, 227(3). 10.1242/jeb.246512

Husby, A. (2020). On the use of blood samples for measuring DNA methylation in ecological epigenetic studies. Integrative and Comparative Biology, 60(6), 1558–1566. 10.1093/icb/icaa123

Husby, A. (2022). Wild epigenetics: Insights from epigenetic studies on natural populations. Proceedings of the Royal Society B: Biological Sciences, 289(1968), 20211633. 10.1098/rspb.2021.1633

Jiang, N., Wang, L., Chen, J., Wang, L., Leach, L., & Luo, Z. (2014). Conserved and divergent patterns of DNA methylation in higher vertebrates. Genome Biology and Evolution, 6(11), 2998–3014. 10.1093/gbe/evu238

Klughammer, J., Romanovskaia, D., Nemc, A., Posautz, A., Seid, C. A., Schuster, L. C., Keinath, M. C., Lugo Ramos, J. S., Kosack, L., Evankow, A., Printz, D., Kirchberger, S., Ergüner, B., Datlinger, P., Fortelny, N., Schmidl, C., Farlik, M., Skjærven, K., Bergthaler, A., … Bock, C. (2023). Comparative analysis of genome-scale, base-resolution DNA methylation profiles across 580 animal species. Nature Communications, 14(1), 232. 10.1038/s41467-022-34828-y

Korthauer, K., Chakraborty, S., Benjamini, Y., & Irizarry, R. A. (2019). Detection and accurate false discovery rate control of differentially methylated regions from whole genome bisulfite sequencing. Biostatistics, 20(3), 367–383. 10.1093/biostatistics/kxy007

Krueger, F. (2013). Reduced Representation Bisulfite-Seq-A Brief Guide to RRBS What is RRBS? https://github.com/FelixKrueger/TrimGalore

Krueger, F., & Andrews, S. R. (2011). Bismark: A flexible aligner and methylation caller for Bisulfite-Seq applications. Bioinformatics, 27(11). 10.1093/bioinformatics/btr167

Laine, V. N., Sepers, B., Lindner, M., Gawehns, F., Ruuskanen, S., & van Oers, K. (2022). An ecologist’s guide for studying DNA methylation variation in wild vertebrates. Molecular Ecology Resources. 10.1111/1755-0998.13624

Lawrence, M., Huber, W., Pagès, H., Aboyoun, P., Carlson, M., Gentleman, R., Morgan, M. T., & Carey, V. J. (2013). Software for Computing and Annotating Genomic Ranges. PLoS Computational Biology, 9(8). 10.1371/journal.pcbi.1003118

Lea, A. J., Vilgalys, T. P., Durst, P. A. P., & Tung, J. (2017). Maximizing ecological and evolutionary insight in bisulfite sequencing data sets. Nature Ecology and Evolution, 1(8). 10.1038/s41559-017-0229-0

Liao, Y., Smyth, G. K., & Shi, W. (2014). FeatureCounts: An efficient general purpose program for assigning sequence reads to genomic features. Bioinformatics, 30(7), 923–930. 10.1093/bioinformatics/btt656

Long, H. K., King, H. W., Patient, R. K., Odom, D. T., & Klose, R. J. (2016). Protection of CpG islands from DNA methylation is DNA-encoded and evolutionarily conserved. Nucleic Acids Research, 44(14), 6693–6706. 10.1093/nar/gkw258

Martin, M. (2011). Cutadapt removes adapter sequences from high-throughput sequencing reads. EMBnet.Journal, 17, 10–12. 10.14806/ej.17.1.200.

Merenciano, M., Larue, A., Groza, C., Vieira, C., Robollo, R., & Goubert, C. (2024). Chapter 6 Epigenetics and genotypic variation: A transposable elements’ perspective. In C. M. Guerrero-Bosagna (Ed.), On Epigenetics and Evolution (1st ed.). Imprint: Academic Press. 10.1016/C2022-0-01235-6

Moore, L. D., Le, T., & Fan, G. (2013). DNA methylation and its basic function. Neuropsychopharmacology, 38(1), 23–38. 10.1038/npp.2012.112

Ni, P., Nie, F., Zhong, Z., Xu, J., Huang, N., Zhang, J., Zhao, H., Zou, Y., Huang, Y., Li, J., Xiao, C. Le, Luo, F., & Wang, J. (2023). DNA 5-methylcytosine detection and methylation phasing using PacBio circular consensus sequencing. Nature Communications, 14(1), 4054. 10.1038/s41467-023-39784-9

Olova, N., Krueger, F., Andrews, S., Oxley, D., Berrens, R. V., Branco, M. R., & Reik, W. (2018). Comparison of whole-genome bisulfite sequencing library preparation strategies identifies sources of biases affecting DNA methylation data. Genome Biology, 19(1). 10.1186/s13059-018-1408-2

Pasquesi, G. I. M., Adams, R. H., Card, D. C., Schield, D. R., Corbin, A. B., Perry, B. W., Reyes-Velasco, J., Ruggiero, R. P., Vandewege, M. W., Shortt, J. A., & Castoe, T. A. (2018). Squamate reptiles challenge paradigms of genomic repeat element evolution set by birds and mammals. Nature Communications, 9(1). 10.1038/s41467-018-05279-1

Paun, O., Verhoeven, K. J. F., & Richards, C. L. (2019). Opportunities and limitations of reduced representation bisulfite sequencing in plant ecological epigenomics. In New Phytologist (Vol. 221, Number 2). 10.1111/nph.15388

Promsawan, K., Srichomthong, C., Pongpanich, M., & Shotelersuk. (2025). A comparison of DNA methylation detection between HiFi sequencing and whole genome bisulfite sequencing in monozygotic twins with Down syndrome. PLOS ONE, *20*(8 August). 10.1371/journal.pone.0329593

Raine, A., Manlig, E., Wahlberg, P., Syvänen, A. C., & Nordlund, J. (2017). SPlinted Ligation Adapter Tagging (SPLAT), a novel library preparation method for whole genome bisulphite sequencing. Nucleic Acids Research, 45(6). 10.1093/nar/gkw1110

Shafi, A., Mitrea, C., Nguyen, T., & Draghici, S. (2018). A survey of the approaches for identifying differential methylation using bisulfite sequencing data. In Briefings in bioinformatics (Vol. 19, Number 5). 10.1093/bib/bbx013

Shealy, E. P., Schwartz, T. S., Cox, R. M., Reedy, A. M., & Parrott, B. B. (2025). DNA methylation-based age prediction and sex-specific epigenetic aging in a lizard with female-biased longevity. Sci. Adv, 11, 31. https://www.science.org

Sigurpalsdottir, B. D., Stefansson, O. A., Holley, G., Beyter, D., Zink, F., Hardarson, M., Sverrisson, S., Kristinsdottir, N., Magnusdottir, D. N., Magnusson, O., Gudbjartsson, D. F., Halldorsson, B. V., & Stefansson, K. (2024). A comparison of methods for detecting DNA methylation from long-read sequencing of human genomes. Genome Biology, 25(1), 69. 10.1186/s13059-024-03207-9

Silva, C., Machado, M., Ferrão, J., Sebastião Rodrigues, A., & Vieira, L. (2022). Whole human genome 5’-mC methylation analysis using long read nanopore sequencing. Epigenetics, 17(13). 10.1080/15592294.2022.2097473

Simpson, J. T., Workman, R. E., Zuzarte, P. C., David, M., Dursi, L. J., & Timp, W. (2017). Detecting DNA cytosine methylation using nanopore sequencing. Nature Methods, 14(4). 10.1038/nmeth.4184

Smit, A., Hubley, R., & Grenn, P. (2015). RepeatMasker Open-4.0. RepeatMasker Open-4.0.7. http://www.repeatmasker.org

Smith, T. F., & Waterman, M. S. (1981). Identification of common molecular subsequences. Journal of Molecular Biology, 147(1). 10.1016/0022-2836(81)90087-5

Stuart, K. C., Oomen, R. A., Tigano, A., Wellenreuther, M., Wold, J., Field, D. L., & Mérot, C. (2026). A Beginner’s Guide to Structural Variants in Eco-Evolutionary Population Genomics. In Molecular Ecology (Vol. 35, Number 2). John Wiley and Sons Inc. 10.1111/mec.70216

Tanaka, K., & Okamoto, A. (2007). Degradation of DNA by bisulfite treatment. Bioorganic and Medicinal Chemistry Letters, 17(7). 10.1016/j.bmcl.2007.01.040

Terzian, P., Vandecasteele, C., Lledo, J., Serre, R. F., Sabban, J., Kuchly, C., Pitel, F., Leroux, S., Demars, J., Iannuccelli, N., Fève, K., Bonnet, M., Gaspin, C., Milan, D., Iampietro, C., Klopp, C., & Donnadieu, C. (2025). Pig and quail CpG methylation datasets from short and long read sequencing technologies. Scientific Data , 12(1), 556. 10.1038/s41597-025-04769-4

Treangen, T. J., & Salzberg, S. L. (2012). Repetitive DNA and next-generation sequencing: Computational challenges and solutions. In Nature Reviews Genetics (Vol. 13, Number 1). 10.1038/nrg3117

Vernaz, G., Malinsky, M., Svardal, H., Du, M., Tyers, A. M., Santos, M. E., Durbin, R., Genner, M. J., Turner, G. F., & Miska, E. A. (2021). Mapping epigenetic divergence in the massive radiation of Lake Malawi cichlid fishes. Nature Communications, 12(1). 10.1038/s41467-021-26166-2

Villicaña, S., & Bell, J. T. (2021). Genetic impacts on DNA methylation: research findings and future perspectives. Genome Biology, 22(1). 10.1186/s13059-021-02347-6

Zhang, Y., Baheti, S., & Sun, Z. (2018). Statistical method evaluation for differentially methylated CpGs in base resolution next-generation DNA sequencing data. Briefings in Bioinformatics, 19(3), 374–386. 10.1093/bib/bbw133

Zhou, D., & Robertson, K. D. (2016). Role of DNA Methylation in Genome Stability. In Genome Stability: From Virus to Human Application (pp. 409–424). Elsevier Inc. 10.1016/B978-0-12-803309-8.00024-0

Ziller, M. J., Hansen, K. D., Meissner, A., & Aryee, M. J. (2015). Coverage recommendations for methylation analysis by whole-genome bisulfite sequencing. Nature Methods, 12(3), 230–232. 10.1038/nmeth.3152

